# The thylakoid K^+^ exchange antiporter KEA3 affects NPQ dynamics and growth in the green algae *Chlamydomonas reinhardtii*

**DOI:** 10.64898/2026.11.25.769136

**Authors:** Isabell Andree, Tobias Wunder, Sarah Käbe, Betül Aslantas, Jürgen Eirich, Hans-Henning Kunz, Iris Finkemeier, Felix Buchert, Ute Armbruster

## Abstract

The highly variable environmental conditions that photosynthetic organism experience in nature require rapid and long-term acclimatory responses. Light and CO_2_ availability are tightly linked within the cell. When light intensity rises, CO_2_ fixation accelerates, causing intracellular CO_2_ to become limiting for photosynthesis. Nonphotochemical quenching (NPQ) mechanisms prevent over-excitation of the photosynthetic electron-transport chain and consequent damage by reactive oxygen species. Energy-dependent quenching (qE) is the fastest NPQ component and responds to thylakoid-lumen acidification, a consequence of photosynthesis-limiting CO_2_ concentrations. In vascular plants, the thylakoid K⁺/H⁺ antiporter KEA3 is required for qE downregulation after a high-to-low light transition, transiently enhancing photosynthetic quantum yield. Here, we demonstrate that the same holds for the unicellular green alga *Chlamydomonas reinhardtii* (Cr). Unlike vascular plants, CrKEA3 also contributes to qE relaxation in the dark and influences growth. The *crkea3* mutants from higher light intensities, showed increased qE compared to the wild type (WT) background and grew more slowly. The growth reduction was accompanied by increased accumulation of low-CO_2_-induced (LCI) proteins, suggesting that *crkea3* mutants experience a relative CO_2_ deficit. Our data suggest that KEA3 activity modulates multiple regulatory layers of photosynthesis in unicellular green algae, extending beyond the functions previously described for vascular plants.

## Introduction

Light conditions in nature are highly variable. Photosynthetic organisms, which rely on light as their primary energy source, must rapidly adjust to changes in light intensity for optimal growth and reproduction. Heat dissipation through nonphotochemical quenching (NPQ) constitutes a regulatory feedback loop that is activated when light energy is in excess, thereby preventing the formation of reactive oxygen species and the resulting cellular damage (reviewed by (Niyogi and Truong, 2013; Goss and Lepetit, 2015). The fastest NPQ-component is energy-dependent quenching (qE), which is activated upon acidification of the thylakoid lumen. Consequently, qE is linked to the trans-thylakoid proton-motive force (PMF), which comprises a proton concentration gradient (ΔpH) and an electrical potential difference (ΔΨ).

The PMF is generated via the light reactions of photosynthesis through water-splitting and electron-proton symport and powers ATP synthesis via the chloroplast ATP synthase (Kramer et al., 2003; Eberhard et al., 2008; Nelson and Junge, 2015). When the rate of the light reactions, e.g., under high-light conditions, exceeds the capacity of downstream energy-consuming processes, protons accumulate in the lumen, activating qE, which in turn dampens electron flow through the photosystems (Müller et al., 2001). In the dark, proton influx into the lumen abruptly deceases; the ATP synthase continues proton efflux, thereby collapsing the PMF and allowing qE to relax.

In vascular plants, e.g. the model species Arabidopsis, the PsbS protein is required for qE induction in response to low lumen pH (Niyogi et al., 1998; Li et al., 2004). The PsbS protein accumulation is mostly independent of the light conditions (Alter et al., 2012; Kouřil et al., 2013). The single-cell green model *Chlamydomonas reinhardtii*, (*C. reinhardtii*) also possesses PsbS, However, in this organism pH sensing and the qE response mainly rely on light-harvesting-complex-type stress-related proteins (LHCSRs), which are absent from higher plants (Peers et al., 2009; Bonente et al., 2011; Dinc et al., 2016). LHCSR3 is the principal qE contributor and also involved in state transitions (qT), a process reliant on the redistribution of LHCII antenna between photosystems (Roach and Na, 2017; Steen et al., 2022); LHCSR3 expression and accumulation is highly dependent on environmental conditions (Petroutsos et al., 2016; Ruiz-Sola et al., 2023). Growth-light intensity influences the qE capacity of cells via the phototropin blue-light receptor, which activates *LHCSR3* expression (Petroutsos et al., 2016). In addition, low cellular CO₂ levels stimulate *LHCSR3* expression together with genes of the carbon-concentrating mechanism (CCM) (Fang et al., 2012; Ruiz-Sola et al., 2023).

For vascular plants, fast relaxation of qE after a transition from excess to limiting light conditions requires the thylakoid K⁺ exchange antiporter KEA3 (Armbruster et al., 2014; von Bismarck et al., 2026). KEA3 activity replaces lumenal protons with potassium ions, thereby reducing the proton concentration in the lumen and consequently qE without affecting the total proton-motive force (PMF)(Armbruster et al., 2014; von Bismarck et al., 2023). In the absence of KEA3, CO₂ fixation is transiently lower after high-to-low light transitions (Armbruster et al., 2014; von Bismarck et al., 2026). However, KEA3 activation does not only affect the lumen pH: after high to low light transitions, the stromal pH is also transiently higher in *kea3* mutants than in the wild type (WT) (Windenbach et al., 2026).

The KEA3 protein is present throughout photosynthetic eukaryotes (Kunz et al., 2024). While its transport domain is highly conserved, a regulatory stromal domain shows greater variability (Armbruster et al., 2014; von Bismarck et al., 2026), suggesting that regulatory signals may differ among lineages. The C-terminal regulatory region of *Arabidopsis thaliana* KEA3 interacts with ATP and ADP and undergoes pH-dependent conformational changes that are linked to its activation and to qE relaxation (Uflewski et al., 2024). In the diatom *Phaeodactylum tricornutum*, KEA3 is regulated by a Ca²⁺-binding EF-hand motif in the regulatory domain, a feature that is absent from the green lineage (Seydoux et al., 2022). Nevertheless, KEA3’s function in qE relaxation is conserved in this diatom, even though the molecular components of qE differ extensively from vascular plants (Goss and Lepetit, 2015). This functional conservation across diatoms and vascular plants suggests that KEA3 may likewise facilitate qE relaxation in unicellular green algae, a role that has not yet been investigated.

In the present study we generated and characterized KEA3 loss-of-function mutants of *C. reinhardtii* (*crkea3*). By comparing the mutants with wild-type cells, we assessed the impact of KEA3 deficiency on qE dynamics, growth, and proteome composition, thereby uncovering functions that appear to be specific to green algae.

## Material and methods

### Algal strains

The wild type CC-5325 and *kea3* knock-out strains, *crkea3-3* (LMJ.RY0402.115298) and *crkea3-4* (LMJ.RY0402.070121), were obtained from the CLiP collection (Li et al., 2019). The knock-out mutants contain CIB1 cassette insertions at locus *Cre16.g687450*, which were characterized by sequencing the CIB1 flanking sequences generated by PCR amplifications using gene and cassette specific primers from the genomic DNA (see Table S1-2 for sequencing results and primer sequences).

The *crkea3* mutants *crkea3-1* and *crkea3-2* were generated in the CC-406 background using CRISPR/Cas9-mediated genome editing as described (Wunder et al., 2026), following established protocols (Greiner et al., 2017; Kelterborn et al., 2022). Guide RNAs were designed with the CRISPOR online tool (http://crispor.tefor.net/) to target exon 1 and exon 2 of *CrKEA3*. Synthetic crRNAs were annealed with tracrRNA (Integrated DNA Technologies, #1072533) to form gRNAs, which were subsequently complexed with Alt-R® S. pyogenes Cas9 nuclease V3 (Integrated DNA Technologies, #1081058). The resulting Cas9–gRNA ribonucleoprotein complexes were co-transformed into *Chlamydomonas* cells together with a mutation oligonucleotide containing orientation- and frameshift-tolerant STOP codons, as well as the plasmid pCM1-03 (Crozet et al., 2018) conferring spectinomycin resistance. Transformation was performed using a NEPA21 electroporator (Nepa Gene). Transformants were selected on medium containing 10 μg mL⁻¹ spectinomycin and screened by colony PCR. Successful disruption of *CrKEA3* was verified by Sanger sequencing and immunoblot analysis using CrKEA3-specific antibodies. Relevant sequences are provided in Supplemental Fig. S1.

### Algal growth conditions

*Chlamydomonas reinhardtii* cultures were maintained on Tris-acetate-phosphate (Gorman and Levine, 1965)) agar plates containing 1.5% (w/v) agar with nutrients according to (Kropat et al., 2011). *crkea3-1* and *crkea3-2* plates were supplemented with 100 µg/mL spectinomycin. Plates were stored at 20 °C in 12 h light and 12 h dark, with a light intensity of 30 μmol photons s^-2^ m^-2^. Prior to experiments, liquid Tris-phosphate (TP; minimal version of TAP, where acetate was replaced by HCl), high salt (HS, (Sueoka, 1960)) or TAP medium was inoculated with cells from plates and subsequently cultivated in an incubation shaker at 180 rpm and 25 °C under continuous 300 μmol photons s^-2^ m^-2^ (moderate high light: MHL) or 30 μmol photons s^-2^ m^-2^ (low light: LL) supplied by True Daylight Plus LEDs (Polyklima). Liquid cultures were repeatedly diluted to an OD_720_ of 0.1-0.2 to stay in the logarithmic phase. For continuous OD_720_ measurements, cultures were transferred to a Multi-Cultivator MC 1000-OD (MC, Photon Systems Instruments). Precultures of the strains were grown as described under the light intensity to be replicated in the MC. The ODs of the cultures were adjusted to an OD_720_ = 0.1 in a total volume of 60 mL and transferred to the cultivation tubes of the MC. Before adding the cultures, the MC was blanked with the respective medium. Cells were acclimated to the MC conditions for 30 min under the respective light conditions before starting the OD measurements.

### Chlorophyll fluorescence measurements

Chlorophyll *a* fluorescence-based parameters were determined using the Walz Hexagon-Imaging-PAM. Liquid pre-cultures were diluted to an OD_720_ of 0.15 and transferred to 10 mL beakers with stir bars, which were then placed inside the Hexagon-Imaging-PAM on a multi-stirrer. The cells were dark-adapted for 15 min and subsequently illuminated with far red light for 10 min before determining the maximum fluorescence (Fm). In the light the stationary fluorescence (Fs) and maximum fluorescence (Fm’) were determined. NPQ was calculated as (Fm-Fm’)/Fm’ and Φ_PSII_ as (Fm’-Fs)/ Fm’.

### Spot Test growth assessment

Liquid pre-cultures were grown in TP medium under either constant HL or LL and diluted regularly to have all cultures at similar OD_720_ in the log phase. Cell density was determined using a hemocytometer and stereomicroscope with camera and automated analysis using ImageJ (version 1.54g) and then diluted in TP medium to 10^2^, 10^3^, and 4 x 10^3^ cells/10 µL. Of each dilution, 10 µL were spotted onto TP agar plates and incubated in either 700 µmol photons s^-2^ m^-2^ (high light, HL), LL (30 µmol photons s^-2^ m^-2^) or FL (alternating HL and LL in 5 min intervals). Quantification of spot areas was done with ImageJ.

### Immunoblot detection

For generation of a CrKEA3 antibody, the C-Terminus of CrKEA3 (A_486_–P_780_) was expressed in *E. coli* Rosetta (DE3) as a N-terminal His₁₀ fusion (see Table S2 for primers and vectors) and purified by immobilized metal affinity chromatography and size-exclusion chromatography. The recombinant protein was used as an antigen to generate an antibody in rabbits by Davids Biotechnologie. *C. reinhardtii* cultures corresponding to either 1×10^7^ cells or 750 µL of culture at an OD_720_ of 3 were pelleted and resuspended in Lämmli SDS loading dye containing 100 mM DTT to a final volume of 100 µl. Samples were heated at 95°C for 10 min and proteins were separated by SDS-PAGE. Gels were either stained with Coomassie brilliant blue or left unstained for subsequent Western Blotting. Proteins were transferred onto nitrocellulose membrane at 3.5 mA/cm² for 90 min. Following transfer, the membrane was stained with Ponceau S. Membranes were blocked and incubated with antibodies against CrKEA3 (1:200), LHCSR1 (1:1000, Agrisera AS142819), LHCSR3 (1:5000, Agrisera AS142766) or tubulin beta chain (1:500, Agrisera AS10681), followed by an anti-rabbit secondary antibody (1:5000 dilution, Sigma-Aldrich A8275). Signal intensities were quantified by ImageJ (version 1.54g) and corrected for the tubulin beta chain signal from the same blot.

### Sample preparation and LC-MS/MS analysis

Proteins were extracted by boiling *C. reinhardtii* cells in SDT-buffer (100 mM Tris pH 7.6, 4 % SDS, 100 mM DTT) for 5 min as described in (Füßl et al., 2022). Samples were prepared for MS analysis following the SP3 protocol, using TCEP (5 mM) and CAA (14 mM) for reduction and alkylation (Hughes et al., 2019).

Proteins were bound to beads by the addition of EtOH (final concentration 50%) and washed twice with 80% EtOH. They were digested in 50 mM TEAB, pH 8.5 at 37 °C with trypsin. After overnight digestion, peptides were eluted in fractions with 30 μl of each elution buffer (89%, 86% and 82% isopropanol in water and water) (Deng et al., 2021). Peptides were dried by vacuum centrifugation and reconstituted in 0.5% TFA and 2% acetonitrile for LC-MS/MS analysis.

LC-MS/MS analysis of the fractionated peptides was performed by using an EASY-nLC 1200 system coupled to an Orbitrap Exploris 480 mass spectrometer (both Thermo Fisher). Separation of peptides was performed on 20 cm frit-less silica emitters (CoAnn Technologies, 0.75 µm inner diameter), packed in-house with reversed-phase ReproSil-Pur C_18_ AQ 1.9 µm resin (Dr. Maisch). The column was constantly kept at 50 °C. Peptides were eluted in 75 min applying a segmented linear gradient of 0 % to 98 % solvent B (solvent A 0 % ACN, 0.1 % FA; solvent B 80 % ACN, 0.1 % FA) at a flow-rate of 300 nL/min.

MS^1^ scans were acquired at an Orbitrap Resolution of 120 000 with a Scan Range (m/z) of 280-1500, a maximum injection time of 100 ms and a normalized AGC Target of 300 %. For fragmentation only precursors with charge states 2-6 were considered. Up to 20 Dependent Scans were taken. For dynamic exclusion the exclusion duration was set to 40 sec and a mass tolerance of +/- 10 ppm. The Isolation Window was set to 1.6 m/z with no offset. A normalized collision energy of 30 was used. MS^2^ scans were taken at an Orbitrap Resolution of 15 000, with a fixed First Mass (m/z) = 100. Maximum injection time was 150 ms and the normalized AGC Target 5 %.

Data was processed using Fragpipe 23.0 with MSFragger 4.3, IonQuant 1.11.11 and Philosopher 5.1.1, searched against the Phytozome Reference Proteome for *Chlamydomonas reinhardtii* v5.6 including common contaminants and decoys. The LFQ-MBR template was used. All other settings were kept at default. The reports were imported and further processed with R 4.0.0 quantifying protein groups by using the MaxLFQ intensities.

For post processing data analysis, after log_2_ transformation, missing values were imputation based on quantile regression per run (imputeLCMD version 2.1, (Wei and Wang, 2023)) and limma (version 3.46.0, (Phipson et al., 2016)) was used for statistical differential expression analysis by empirical Bayes moderation.

### Computational and statistical analysis

Statistical analysis was performed by conducting one-way analyses of variance (ANOVA) to determine significant effects (p < 0.05). Prior to ANOVA, the assumptions of normality and homogeneity of variances were tested. Normality of residuals was assessed using the Shapiro-Wilk test and homogeneity of variances using Levene’s test. ANOVA was only conducted, if both assumptions were met. Tukey’s post-hoc test was applied to identify pairwise differences between genotypes. If assumptions were not met, a non-parametric Kruskal-Walis analysis was performed with Dunn’s posthoc.

### Sequencing and sequence alignments

The analysis of the insertion sites of *crkea3-3* and *crkea3-4* was based on the *C. reinhardtii* genome v6.1 (Craig et al., 2023). Sanger sequencing was conducted by Microsynth SeqLab GmbH (Göttingen). Resulting sequences were analysed using Benchling (https://benchling.com).

## Results

### Identification and characterization of *crkea3* knock out strains

Initially, we obtained the CLiP mutant strains: LMJ.RY0402.115298 and LMJ.RY0402.070121 (Li et al., 2019); both alleles carry predicted insertions in *Cre16g687450*, the gene encoding the only homolog of plant KEA3 (Armbruster et al., 2014). In parallel, using a CRISPR-Cas9 approach optimized for *C. reinhardtii* (Kelterborn et al., 2022). According to the insertion sites in the gene, the CRISPR-Cas9 strains were designated *crkea3-1* and *crkea3-2*, and CLiP mutants as *crkea3-3* and *crkea3-4*, respectively (Fig. 1A). The *crkea3-1* and *crkea3-2* lines are in the CC-406 background strain and contain respective in-frame stop codons in the first and second exon of *CrKEA3* (Fig. 1A, Fig. S1). The *crkea3-3* and *crkea3-4* mutants, in the CC-5325 background, were verified with gene specific primers flanking each insertion and with insertion specific primers (Fig. 1B). Sequencing of the amplification products showed that *crkea3-3* has an insertion in exon 2 that, in addition to the CIB1 cassette, carries a fragment of the vector pMJ016c, yielding an ∼3.5 kb insertion (Fig. 1A, Supplemental Table S1-2). In *crkea3-4*, the CIB1 cassette resides in exon 11 and is accompanied by a deletion extending from exon 11 through exon 12 and part of intron 12 (Fig. 1A). Loss of the CrKEA3 protein in all mutant strains was confirmed by immunoblotting of total cell extract using an antibody directed against the C-terminal regulatory region (Fig. 1C).

**Figure 1.**
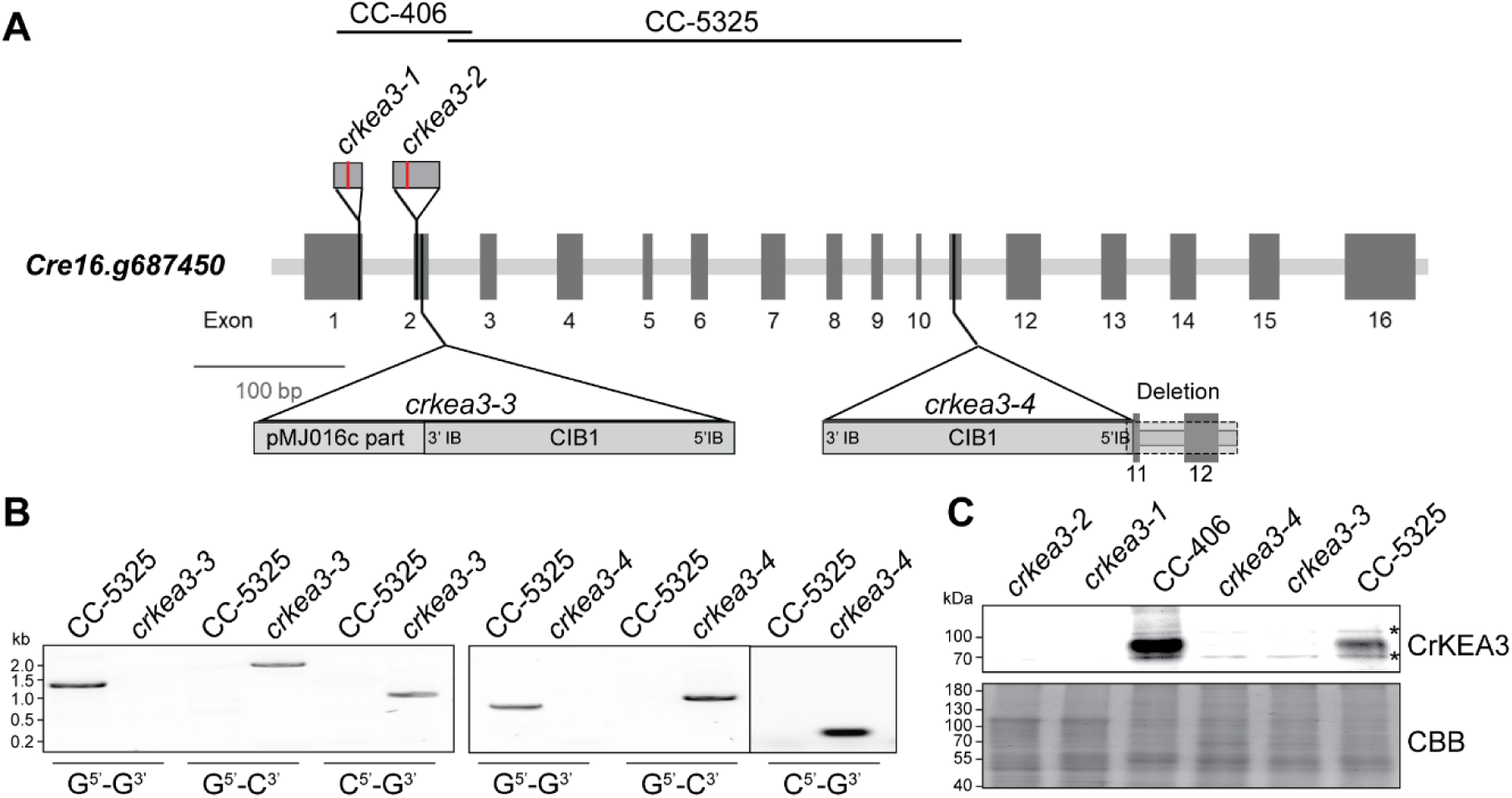
Generation and identification of *kea3* mutants in *Chlamydomonas reinhardtii*. (A) Gene model of the KEA3 encoding gene *Cre16.g687450* of *Chlamydomonas reinhardtii* with CRISPR-Cas introduced insertions in the first and second exon yielding *crkea3-1* and *crkea3-2* respectively and random mutagenesis introduced cassettes (CIB1) of *crkea3-3* and *crkea3-4* ordered from the CLiP library (LMJ.RY0402.115298 and LMJ.RY0402.070121, respectively). The direction of the insertion is indicated by 3’ and 5’ insertion borders (IB). (B) Validation of cassette insertion in *crkea3-3* and *crkea3-4* using specific primers. Sequencing of the cassette (C)- gene (G) amplification products showed that the *crkea3-3* insertion contains a fragment of the transformation vector (pMJ016c) in addition to the cassette (CIB) and that in *crkea3-4* a small part of the cassette is deleted together with a 3’ genetic fragment comprising part of exon 11 and the entire exon 12. (C) An antibody against the CrKEA3 C-terminus detects a specific signal at the expected size of the mature protein (84 kDa) in the total protein extracts (TPE) of the two wildtype strains CC-406 and CC-5325. A TPE gel stained with Coomassie brilliant blue (CBB) is shown as a loading control. Asterisks indicates cross-reactions of the CrKEA3 antibody.

### Loss of CrKEA3 leads to higher NPQ induction capacity and changes in NPQ dark relaxation

To assess how CrKEA3 deficiency affects NPQ during and after light regimes, cells were grown photoautotrophically in liquid minimal medium (TP) illuminated with 300 µmol photons m^-2^ s^-1^ (hereafter moderate high light, MHL). NPQ induction was monitored in stirred cultures under MHL and in a separate experiment under a higher light intensity of 700 µmol photons m^-2^ s^-1^ (high light, HL). Both CLiP mutants (*crkea3-3* and *crkea3-4*) showed overall a high similarity. They displayed a markedly faster NPQ rise than their WT background, especially during the first two minutes of illumination (Fig. 2A). After about five minutes the mutant curves approached the WT values, but a second, slow, increase in NPQ was observed in the mutants, whereas the WT maintained a relatively stable NPQ throughout the remaining light phase. At the end of the illumination, the differences between WT and CLiP mutant NPQ were more pronounced under MHL (ΔNPQ^CLiP−WT^ = 0.7) than under HL (ΔNPQ^CLiP−WT^ = 0.5). The two CRISPR-Cas mutants (*crkea3-1* and *crkea3-2*) were less similar during the initial induction, in which only *crkea3-1* had higher NPQ than WT in the first five min in the light, yet both exhibited elevated NPQ at the end of light exposure compared with their respective WT strain (ΔNPQ^crkea3-1-WT^ = 0.9 (MHL) and 0.5 (HL); ΔNPQ^crkea3-2-WT^ = 1.6 (MHL) and 1.7 (HL)). For all experiments of MHL grown cultures, most of the NPQ induced in the light relaxed within the first three minutes in the dark, suggesting qE as the main contributor (Steen et al., 2022). All genotypes in a given experiment arrived at similar NPQ values after 14 min in the dark. These were lower than after 3 min, suggesting additional contributions from other more slowly relaxing components to light NPQ.

**Figure 2.**
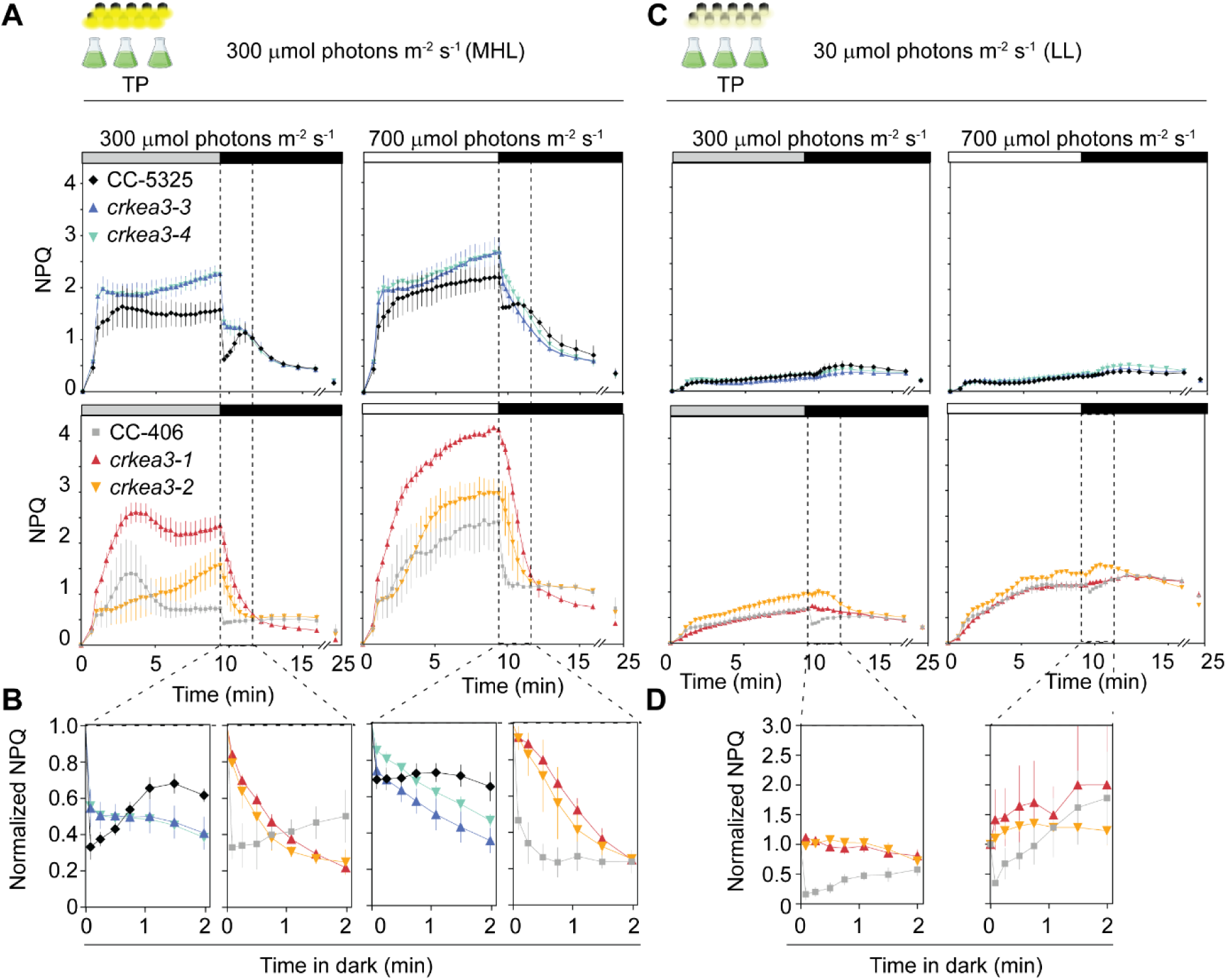
Lack of KEA3 in *C. reinhardtii* leads to higher NPQ induction and changes in NPQ relaxation in the dark. (A) Wildtype and *crkea3* strains were grown in liquid TP medium under photoautotrophic conditions at the designated moderate high light intensity (MHL, 300 µmol photons m^-2^ s^-1^) and NPQ was measured during 9 min of either 300 (MHL) or 700 µmol photons m^-2^ s^-1^ (HL) and subsequent recovery in the dark for 14 min. (B) NPQ dynamics after the transition to dark normalized to NPQ in the light (1.0) and NPQ after 14 min darkness (0). (A-B) Shown is the average ± SD (N = 6; except HL lower panel: N = 3). (C) Wildtype and *crkea3* strains were grown in liquid TP medium under photoautotrophic conditions at the designated low light intensity (LL, 30 µmol photons m^-2^ s^-1^) and NPQ was measured during 9 min of either 300 (MHL) or 700 µmol photons m^-2^ s^-1^ (HL) and subsequent recovery in the dark for 14 min. (D) NPQ dynamics after the transition to dark normalized to NPQ in the light (1.0) and NPQ after 14 min darkness (0) for the wildtype CC-406 and respective mutant strains. (C-D) Shown is the average ± SD of N=3 for HL and N=6 for MHL.

The NPQ response within the first 3 min after switching the MHL actinic light off (for simplicity now referred to as qE, although it may include smaller contributions of other NPQ components (Steen et al., 2022)) was highly dynamic in the WT strains, particularly in CC-5325, but to a lesser extent also in CC-406. For visualization of the qE relaxation kinetics, independent of total NPQ induced in the light, NPQ was normalized (NPQ_End of light_ = 1, NPQ_14 min dark_ = 0, Fig 2B). Together the representations show that in the dark both WTs first rapidly relaxed their qE. This was followed by a transient increase within the first 1-2 minutes of dark. The CC-5325 strain showed a triphasic response with qE relaxing again within the first three minutes in the dark, a behavior not found in CC-406. The qE relaxation in the dark was clearly different in the *crkea3* strains compared with their WT. The CLiP mutants showed an initial fast qE relaxation but lacked the subsequent increase observed in the WT, before further relaxing their NPQ. In the CRISPR-Cas mutants, qE relaxed gradually and did not show biphasic behavior. In the dark after HL exposure, qE in WTs showed a less defined biphasic relaxation behavior, while it was severely slowed down in all mutants compared to their WT and lacked obvious phasic behavior (Fig. 2A-B).

Strains were additionally grown in photoautotrophic conditions at a low light (LL) intensity of 30 µmol photons m^-2^ s^-1^, expected to strongly reduce qE capacity (Fig. 2C). When exposed to MHL and HL, CLiP *crkea3* mutants and their WT induced only very low levels of NPQ, which did not relax within the subsequent 14 min dark incubation, indicating that indeed qE contributed little to the NPQ response (Fig. 2C). Notably, the CRISPR-Cas strains and their WT background showed higher NPQ induction in the light than the other strains; NPQ relaxed to some degree within the first 3 min in the dark, showing that the CRISPR-Cas strains and their WT retained some qE capacity, even when growing in LL. The CC-406 background strain showed the biphasic NPQ relaxation in the dark also shown for the highly qE-competent MHL-grown WTs, which was again missing in the *crkea3* mutants (Fig. 2D).

To investigate the effect of different growth media on the NPQ differences between WT and *crkea3* mutant strains, CLiP strains were grown in minimal HS and TAP medium (which supplies acetate as a carbon source) under MHL and then analyzed for NPQ induction and relaxation under MHL actinic light. In both media, NPQ induction was higher in the *crkea3* mutant strains than in the WT (Fig. S2A, B). Again, the most pronounced disparity appeared when the actinic light was turned off: In HS the WT strain showed a triphasic NPQ response similar to that in TP within the first three minutes, while mutants slowly relaxed their NPQ throughout the same time period. For TAP grown strains, the difference in NPQ relaxation between WT and mutans was even more striking: the WT showed a fast relaxation, while mutants instead transiently increased their NPQ. After 3 min in the dark the NPQ arrived at similar levels between the WT and the mutants in both media, supporting that the transient differences in between can be assigned mainly to qE (Fig. S2).

### During periods of increased NPQ, the PSII quantum efficiency of *crkea3* is negatively affected

Maximum PSII quantum efficiency (Fv/Fm) was unchanged by loss of CrKEA3 (Fig. S3). CLiP strains (CC-5325, *crkea3-3* and *crkea3-4*) showed significantly higher Fv/ Fm under low light (LL) than under MHL, a pattern not observed in CC-406, *crkea3-1* and *crkea3-2*. Overall, the CRISPR-Cas lines displayed higher PSII efficiency than the CLiP lines throughout the light-induction experiments (Fig. S4). The effective quantum yield of PSII (Φ_PSII_) inversely mirrored the differences in NPQ between the WT and the *crkea3* mutant strains to some extent (Fig. S4A-B). At the end of the MHL phase, when Φ_PSII_ had reached steady-state, all four *crkea3* mutants exhibited a significantly lower Φ_PSII_ than their WT counterparts (Fig. S4B), consistent with their elevated NPQ at this time point (Fig. 2B). Under HL, Φ_PSII_ values of MHL-grown strains reached generally low levels and no differences between genotypes of either background were detectable (Fig. S4B). The strongest differences in Φ_PSII_ between the mutant and WT appeared when MHL-grown cultures were shifted from MHL to dark: after exposure, mutants had a significantly lower Φ_PSII_ than the corresponding wild-type strains, in line with their slower NPQ relaxation (Fig. 2A-B).

### Lack of CrKEA3 affects photosynthetic dynamics under fluctuating light

Furthermore, the role of CrKEA3 in NPQ relaxation during light fluctuations was investigated. In MHL-grown cultures, qE responded to each light-intensity transition quite rapidly in the WT and much more slowly in the *crkea3* mutants in both backgrounds (Fig. 3A). However, while the CLiP insertion lines reached similar NPQ at the end of each light phase as CC-5325, the *crkea3-1* and *crkea3-2* mutants displayed markedly higher NPQ throughout the entire fluctuating light treatment compared with their respective WT background (CC-406). LL-grown cells showed only minor NPQ differences during light intensity transitions, yet NPQ increased steadily throughout the experiment and peaked at the end of the final 10-min dark phase (Fig. 3B). NPQ induction was slightly lower in *crkea3-1* and *crkea3-2* compared to CC-5325. Across both growth conditions, MHL and LL, the CC-406 WT induced stronger NPQ than CC-5325 during the fluctuating light treatment.

**Figure 3.**
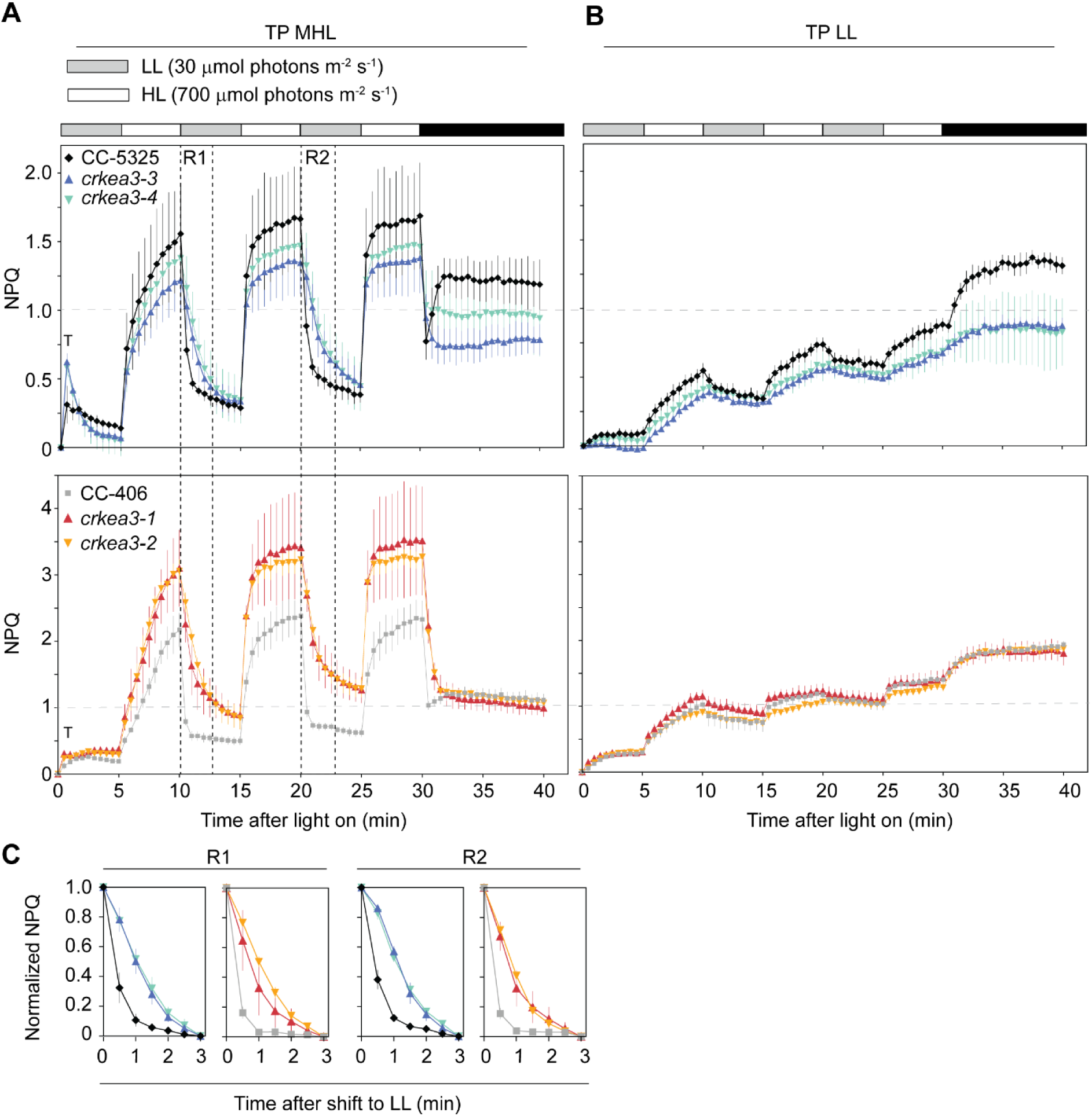
Lack of KEA3 in *C. reinhardtii* leads to slow NPQ relaxation in the light. (A, B) NPQ during low light (LL) and high light (HL) fluctuations and final dark phase (as indicated on top of the graphs) of the wildtype CC-5325 and mutant strains *crkea3-3* and *crkea3-4* (upper panel) and CC-406, *crkea3-1* and *crkea3-2* (lower panel) grown under photoautotrophic conditions in TP with 300 µmol photons m*^-2^* s^-1^ (A, moderate high light, MHL) or 30 µmol photons m*^-2^* s^-1^ (B, low light, LL). R1-R2 indicate the two different relaxation phases in the LL periods following HL; T indicates the phase of transient NPQ in the first low light phase. Note that the y-axis of the upper and lower panel has not the same scale. For orientation a dashed grey line indicates the NPQ value of 1. (C) NPQ dynamics after the transition from high to low light normalized to NPQ at the end of the preceding high light phase (5 min) and NPQ at the end of the subsequent low light phase (5 min). (A-C) Shown is the average of N=6 ± SD

For MHL-grown strains, four clear phases of NPQ differences between the *crkea3* and their corresponding WT strains could be observed (Fig. 4A): during the transient (T) NPQ phase directly after transitions from dark to LL, all mutants exhibited an NPQ overshoot roughly twice the WT average (CC-5325: 0.30 vs *crkea3*: 0.60; CC-406: 0.12 vs *crkea3*: 0.27). This qE overshoot persisted when the CLiP strains were cultivated in minimal HS medium or carbon-source supplemented TAP (Fig. S5). The next clear differences could be observed during two rounds of qE relaxation (R1-R2), when cells were switched from HL to LL: As was previously shown for vascular plants (Armbruster et al., 2014; von Bismarck et al., 2023; von Bismarck et al., 2026), lack of KEA3 significantly slowed down qE relaxation during such light intensity transition (Fig. 3C). Also here, the phenotypic difference in the CLiP lines was independent of the growth medium (Fig. S5). The fourth phase revealing a specific qE difference between WT and mutants was during NPQ relaxation in the dark, similar to that reported for the light induction and relaxation experiments: WT cells of both backgrounds showed a biphasic qE response: an initial NPQ drop within 30 s of darkness was followed by a rise to a stable dark level over the next ∼2 min (Fig. 3A). In contrast, *crkea3* mutants relaxed qE continuously throughout the dark period. This phenotype also appeared for CLiP mutants grown in HS (Fig. S5). CLiP *crkea3* strains grown in TAP increased their NPQ transiently after transition to dark as was reported for the simple light induction/ dark relaxation experiments (Fig. S2B)

**Figure 4.**
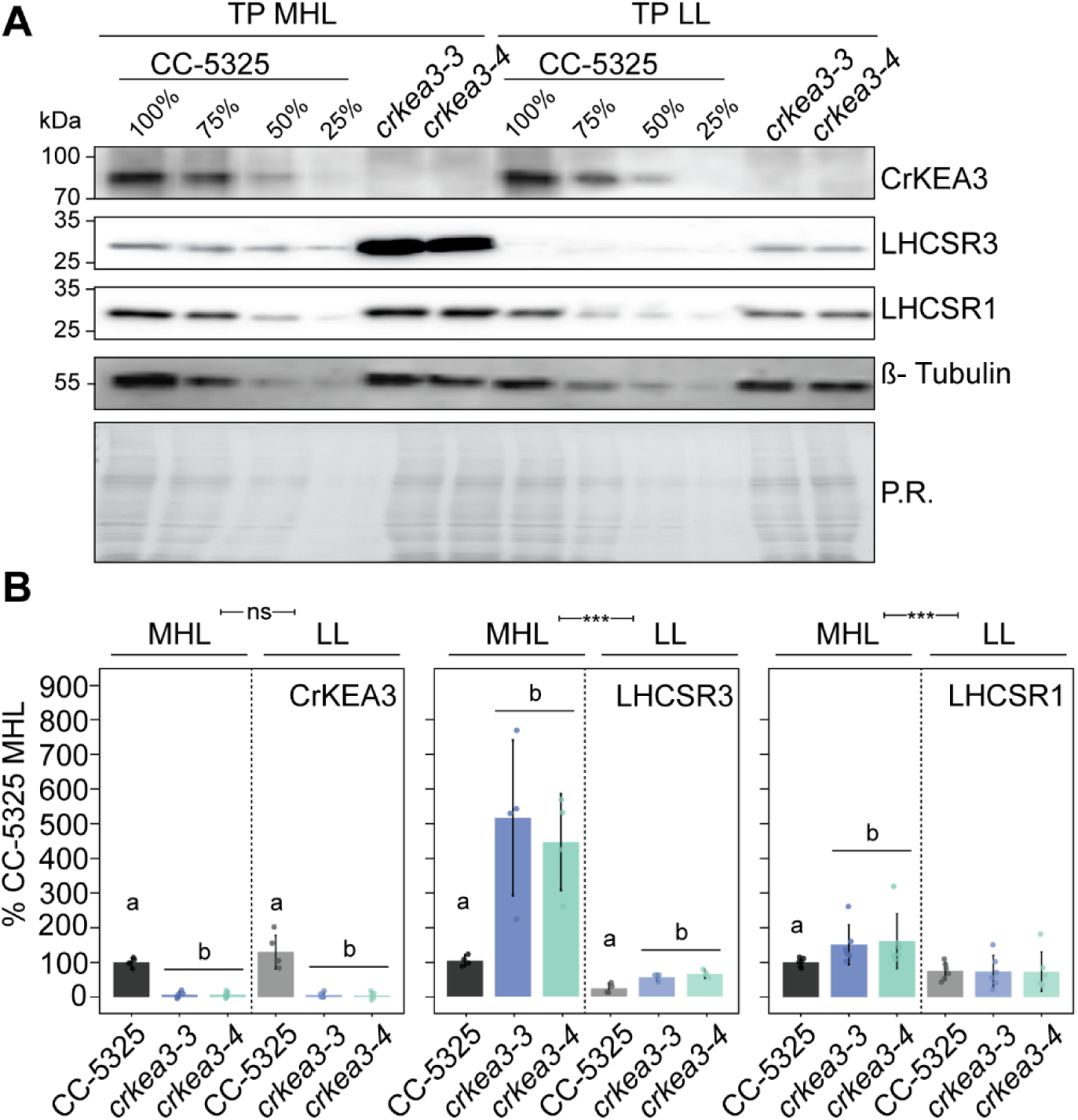
The quenching-inducing LHCSR proteins show increased accumulation in *crkea3*. (A) Immunoblot analysis of total protein extract from CC-5325, *crkea3-3* and *crkea3-4* grown in TP liquid cultures at 300 (MHL) or 30 µmol photons m^-2^ s^-1^ (LL) using antibodies against CrKEA3, LHCSR3, LHCSR1 and β-tubulin as loading control. Molecular size markers are indicated on the left. Ponceau Red (P.R.) stain of the membrane prior to immune-detection is shown as an additional loading control. Representative blots are shown. (B) Signal intensities of chemiluminescence corrected against β-tubulin shown as % CC-5325 MHL. Asterisks indicate significant effect of growth light condition (p< 0.0005); ns not significant. Lower case letters identify groups within the light treatment that differ significantly (ANOVA + Tukey or Kruskal Wallis + Dunn, *p < 0.05).

A negative effect of the higher NPQ at the expense of Φ_PSII_ was mainly seen in the CLiP lines during the entire low light phases of the fluctuating light (Fig. S6). CC-406 based *crkea3* strains only had lower Φ_PSII_ than their WT right after the transition from high to low light.

In summary, *crkea3* mutants in CC-5325 and CC-406 backgrounds showed some striking similarities, when compared to their WTs: in qE competent cells (grown in MHL), the transient qE response after shift from dark to low light was stronger in the mutants and qE relaxation after high to low light transitions was severely delayed. These are both phenotypes that have been previously described for *kea3* mutants of vascular plants (Armbruster et al., 2014). An algae specific *kea3* phenotype is the difference in dark qE relaxation. Here, both WT strains show a multiphasic behavior with a fast decrease and then transient increase in qE (Fig. 2B-C, Fig 3A). The qE relaxation kinetics were very different in the *crkea3* mutants as compared to their WT. For further characterization of *crkea3* phenotypes, the CLiP *crkea3* mutants were chosen, because of the highly similar NPQ responses in the two mutant strains compared with their WT, the presence of a partial cell wall (Zhang et al., 2022), simplifying growth experiments in minimal media (Davies and Plaskitt, 1971) and its role as a standard reference strain for the CLiP mutant library (Li et al., 2019).

### Quenching-related LHCSR proteins are upregulated in *crkea3* mutants

To understand whether the differences in photosynthetic dynamics observed in the CLiP *crkea3* mutants involve changes in the levels of the known qE-mediators in *C. reinhardtii*, LHCSR1 and LHCSR3, immunoblots were performed on strains grown in MHL and LL at log phase (Fig. 4A). The analysis on one hand confirmed that both mutants lacked the CrKEA3 protein and on the other hand showed that both LHCSR protein levels were higher in cells from MHL than LL (Fig. 4B). A striking difference between the two mutants and their WT CC-5325 background was found in the accumulation of LHCSR3, which was ∼4-fold higher in MHL and ∼2-fold higher in LL (Fig. 4B). LHCSR1 accumulated to significantly higher levels in *crkea3* compared to WT only in MHL, not in LL, but the change (∼50% increase in *crkea3*) was small compared to LHCSR3.

### CrKEA3 effects on growth are conditional

For initial growth analyses, the CLiP strains were grown in multicultivators in TP under MHL. The cells grew fairly slowly and OD_720_ measurements revealed similar growth behaviour of CC-5325 and *crkea3-3* during the first 60 h of growth, reaching values of ∼0.4, whereas *crkea3-4* grew more slowly. While WT continued growth beyond 60 h, growth of both mutants tapered off (Fig. S7A). A similar behaviour was found when cells were grown in HS (Fig. S7B). In both photoautotrophic growth media, CC-5325 reached OD values of ∼ 0.5 at the end of the experiment (100 h in TP, 70 h in HS) and recordings were rather noisy due to the clumping of cells. Thus, we tested growth in TAP medium, which resulted in lower cell clumping in our hands. Under MHL, no difference in growth was observed between strains and all strains reached a final OD_720_ value of ∼0.9 (Fig. S7C). Notably, we observed that *crkea3* mutans grew better than their WT background in LL. Here all strains reached a final OD720 of ∼0.6 with both *crkea3* mutants reaching saturation ∼10 h before the WT (Fig. S7D).

To further investigate growth under photoautotrophic conditions, spot-test analyses were performed. Clones were pre-grown in liquid cultures at MHL and LL, known numbers of cells were spotted onto TP agar plates and grown in LL, HL or fluctuating light (FL, alternating 5 min LL and HL) for 72 h before the area of grown colonies was determined (Fig. 5A-B). The *crkea3* mutants of the MHL-precultures grew worse than their CC-5325 WT. The growth difference was particularly evident on plates which had been incubated under FL (Fig. 5A, C). For LL pre-grown cultures, a different picture emerged: here the *crkea3-4* mutant showed better colony establishment than the other two strains under all three experimental light conditions (Fig. 5B, D). However, on plates from FL statistical analysis revealed that also *crkea3-3* showed a significantly better colony establishment/ growth than CC-5325, suggesting that cells without CrKEA3 have an advantage over the WT, but only when LL-preculture is combined with FL during the drop test analysis.

**Figure 5.**
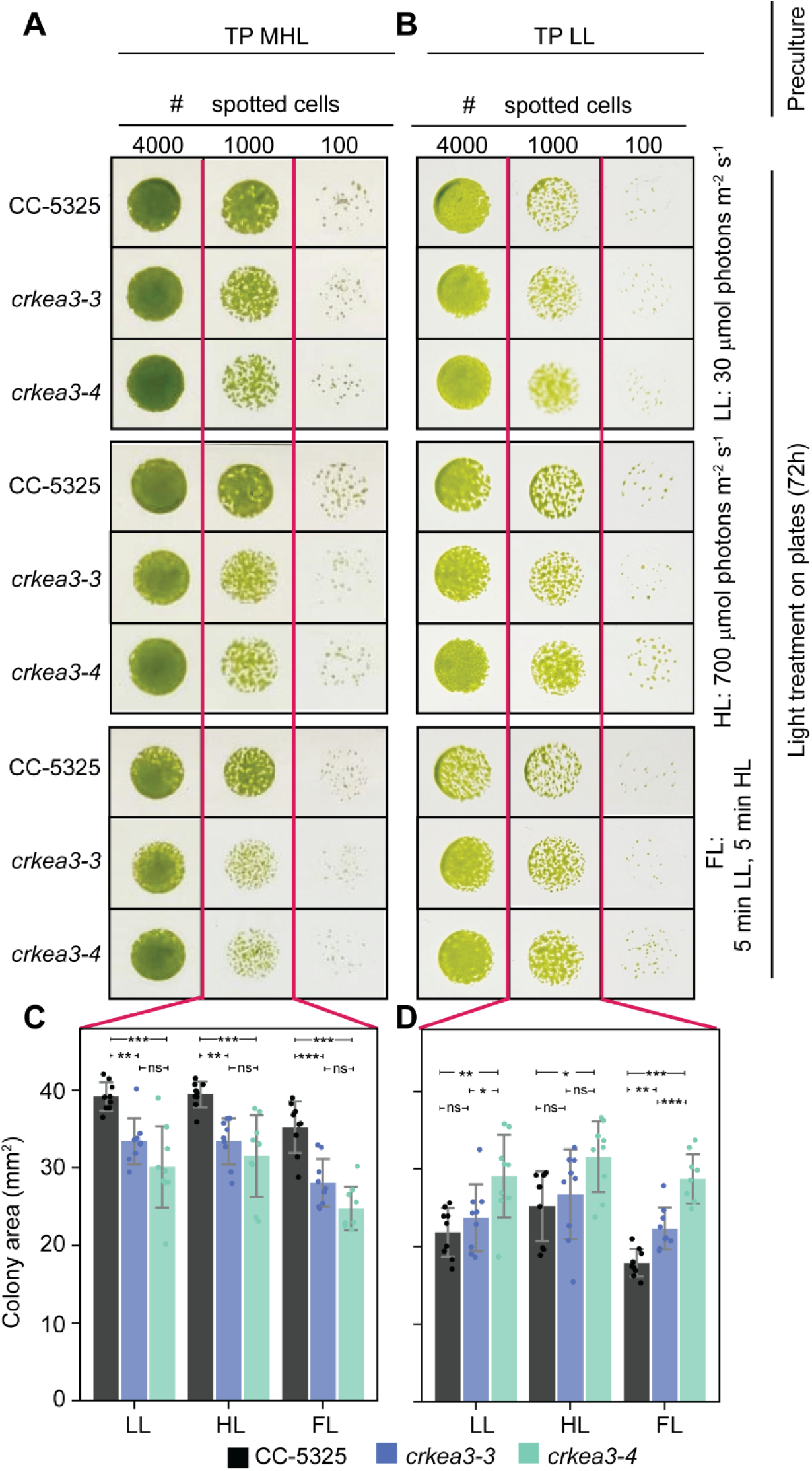
Lack of KEA3 in *C. reinhardtii* leads to contrasting growth behaviour depending on preculture and experimental growth light conditions. (A-B) CC-5325 and c*rkea3* cultures were grown either at 300 (MHL, A) or at 30 µmol photons m^-2^ s^-1^ (LL, B) under photoautotrophic conditions (TP). Cell numbers as indicated were spotted onto TP plates and grown under three different light conditions (LL, 30 µmol photons m^-2^ s^-1^, HL, 700 µmol photons m^-2^ s^-1^ and FL, alternating LL and HL every 5 min) for 72h. Representative plates are shown. (C-D) Quantified area of colonies grown from 1000 cells under the three different light conditions. Averages ±SD is shown for 3 biological with 3 technical replicates each (N=9) Except for LL_HL (middle of D), data were normally distributed and showed equal variance and thus were analyzed using one-way ANOVA followed by Tukey’s post hoc test. For TP_LL_HL a Kruskal-Wallis analysis was performed followed by Dunn’s post-hoc test. Asterisks show that values significantly differ between the genotypes within the condition with * p<0.05, ** p<0.005, *** p<0.0005. ns: not significant.

### Loss of CrKEA3 leads to proteome restructuring

The observed growth phenotypes cannot be explained alone by the differences in photosynthetic parameters and accumulation of quenching-related proteins between WT and the *crkea3* mutants. Also, changes in LHCSR3 accumulation occur as part of a concerted response to environmental stresses and thus the overaccumulation of this protein is indicative of more far-reaching adjustments at the cellular level. To further understand what these may constitute, we performed a quantitative label-free proteome profiling of *crkea3-3*, *crkea3-4* and their corresponding WT grown as liquid TP cultures in MHL or LL (Fig. 6A-C, Supplemental Table S3). We identified proteins that were significantly changed in both mutants compared to WT and found an overlap of 31 differentially expressed proteins in MHL and 36 in LL using the thresholds of log_2_-fold change >1 or < −1 and p-value < 0.01 (Fig. 6C, Table S3). No reminiscent CrKEA3 peptides were detected in either mutant under both light conditions, indicating a complete lack of CrKEA3 in both *crkea3* mutant lines which is in line with our immunoblot analyses (Fig. 1, 4, Table S3).

**Figure 6.**
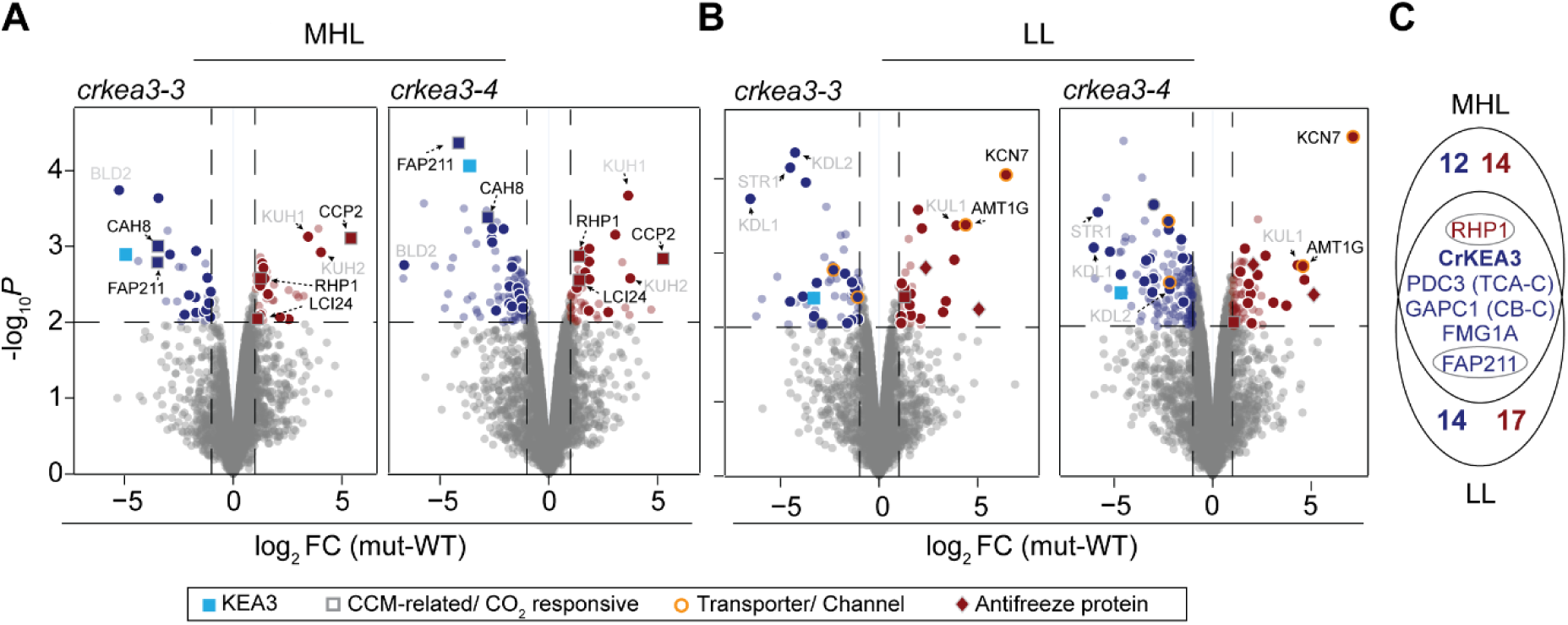
Proteomics highlight differences related to CO_2_ sensing and ion homeostasis. (A-B) Volcano plots correlating LFQ log_2_ fold change and −log_10_ p values of limma analysis (vertical lines at +/- 1, horizontal line at 0.01) of proteins identified in CC-5325 and c*rkea3* cultures grown at 300 (MHL, A) or 30 µmol photons m^-2^ s^-1^ (LL, B) under photoautotrophic conditions (TP). Average of n=3 is shown. (C) Numbers of proteins differentially accumulated between WT and both mutants with P-Values <0.01 and >2-fold change in MHL, LL or both with annotations. TCA-C, TCA-cycle; CB-C, Calvin-Benson-Bassham cycle.

**Figure 7.** Model summarizing the data.

In MHL, five proteins related to CO_2_ sensing and CCM were differentially expressed in the mutants (Fig. 6A). When a less stringent p-value cut-off < 0.05 was employed, 20% (9/46) of the most strongly upregulated proteins in *crkea3* represented proteins known to be regulated in response to CO_2_ concentrations (Supplemental Table S4). These included the low CO_2_-induced CCP1 and CCP2, which are potential envelope bicarbonate transporters (Pollock et al., 2004) as well as LCI24, LCI34, LCI23, LCID, LCI19 and LCI9, but also the high CO_2_-induced Rhesus protein H (RPH1), a potential CO_2_ channel (Soupene et al., 2002; Ruiz-Sola et al., 2023). Also, two proteins without previous annotation were highly upregulated, now termed “*kea3* upregulated in high light” (KUH1 and 2). In addition, two predicted protein kinases were differentially regulated, both of which could potentially be involved in signaling pathways related to the loss of CrKEA3: Cre09.g413400 with an additional cAMP-binding GAF domain was highly upregulated, while Cre12.g552150, also containing a small molecule binding CHASE-domain was downregulated.

The differentially expressed proteins in LL were enriched in transport components (Fig. 6B, Table S5). Particularly, the K^+^ channel homolog KCN7 was highly upregulated in the *crkea3* mutants compared to the WT (>100-fold), and also the ammonium transporter AMT1G, which showed ∼20-fold higher accumulation (Fig. 6B). Two transport proteins for negatively charged metabolites were significantly downregulated, a putative acetate transporter (Cre17.g702900) and a putative UDP-galactose transporter (CreTPT8). Two proteins with anti-freeze domains were upregulated (Cre12.g507200 and Cre10.g430900). Again, we found several previously undescribed proteins to be strongly differentially expressed, and designated them KDL or KUL, for *kea3* downregulated or upregulated in LL, respectively (Table S5).

Six proteins showed differential expression (WT vs. both mutants) under both growth light conditions (Fig. 6C, Table S4-5): the CO_2_-responding RPH1 is the only upregulated protein in the mutants. This was accompanied by a depletion of FAP211, a flagellar associated protein that is upregulated by low CO_2_ (Wang et al., 2016). The pyruvate carboxylase (PDC3) and the glyceraldehyde-3-phosphate dehydrogenase (GAPC1), two key enzymes not only of phototrophic metabolism, were significantly less abundant in the mutants under both conditions. The sixth protein to differ was FMG1A, a protein of the cilia glycocalyx (Hoepfner et al., 2025).

## Discussion

### CrKEA3 affects qE relaxation in low light and in the dark

In vascular plants, KEA3 is involved in fast NPQ (qE) relaxation after transitions from high to low light (Armbruster et al., 2014; von Bismarck et al., 2023; von Bismarck et al., 2026). We show that KEA3 has the same function in qE-competent *C. reinhardtii* grown in MHL conditions. When cells of the two analyzed background strains grown in TP were shifted from high to low light, most of the NPQ relaxed within 1 min (Fig. 3). In the *crkea3* mutants, NPQ decreased only to∼50 % during that minute, and the slower relaxation was accompanied by a slower increase in PSII quantum efficiency (Fig. S6). In vascular plants, KEA3 does not affect the kinetics of transient NPQ induction when shifted from dark to LL; it only modifies the maximal amplitude and the relaxation phase (Armbruster et al., 2014; Wang et al., 2017; Basso et al., 2020; von Bismarck et al., 2026). By contrast, in qE-competent *C. reinhardtii*, CKEA3 largely suppresses the transient component itself. The *crkea3* mutants showed a faster induction than WT followed by a transient peak (Fig. 3, Fig. S5).

A second major effect of CrKEA3 was observed after high-light-to-dark transitions. The qE-competent background strains used in this study displayed a multiphasic qE behavior. Both strains initially relaxed their NPQ rapidly in the dark and then increased it again. The *crkea3* relaxation kinetics in the dark differed strongly from the WT and differences were dependent on actinic light intensity and growth medium, but *crkea3* never showed a rapid qE decline followed by an increase as was seen in the WT (Fig. 2-3, Fig. S2, S5). Thus, the data suggest that KEA3 plays an important role in qE relaxation kinetics in the dark in *C. reinhardtii*. This is different to vascular plants, in which NPQ relaxation in the dark is very similar between *kea3* mutants and WT, and the major effect of KEA3 on NPQ relaxation is after transition to low light (Armbruster et al., 2014; Wang et al., 2017).

Loss of CrKEA3 also leads to higher LHCSR3 levels. Photoreceptor mutants with elevated LHCSR3 display faster, larger qE induction (Wilson et al., 2023). By analogy with PsbS over-expression in plants (Li et al., 2002), one might expect faster qE relaxation, but this has not yet been demonstrated. Consequently, increased LHCSR3 proteins likely contribute to the faster NPQ onset and the overall higher NPQ observed under some conditions in the *crkea3* mutants, but not the slower qE relaxation.

### How does CrKEA3 influence qE relaxation in the dark?

Across nearly all the experimental conditions we examined (except for *crkea3-3* and *crkea3-4* at MHL), the *crkea3* mutant grown in MHL displayed a slow, continuous decline of qE in the dark (Fig. 2, 3). This behavior is consistent with a system in which only the ATP synthase is available to collapse the ΔpH. In WT cells used in this study, however, qE relaxed in a characteristic multiphasic manner: an initial rapid drop was followed by a transient increase in qE. The fast component can be explained by the combined action of CrKEA3 and the ATP synthase in transporting protons out of the lumen into the stroma. Two non-mutually exclusive mechanisms could generate the brief qE “re-rise” that we see in the WT: (i) CrKEA3 H^+^/K^+^ antiport changes direction and protons are transported back into the lumen. A steep K⁺ gradient ([K⁺]_Stroma_ >> [K⁺]_Lumen_) larger than the opposite proton gradient could drive the antiporter in the opposite direction, shuttling H⁺ back into the lumen and switching back on qE. (ii) ATP synthase hydrolyzes ATP to acidify the lumen. In vascular plants the chloroplast ATP synthase is largely inactivated in the dark by redox regulation, but in *C. reinhardtii* the enzyme remains active (Lebok & Buchert, 2024). Consequently, when stromal ATP concentrations are sufficiently high, the ATP synthase can run in reverse, hydrolysing ATP and pumping protons into the lumen, thereby re-acidifying the lumen and re-initiating qE. The following hypothesis for *crkea3* might apply in this case: only the ATP-synthase route for protons out of the lumen remains and thus the lumen proton concentration stays elevated for a longer period, favoring ATP synthesis over hydrolysis and eliminating the transient qE rise.

### Physiological advantage of the rapid, CrKEA3-dependent qE decline in the dark

Our measurements show that, within the first minute after illumination stops, qE-competent wild-type strains exhibit a higher PSII quantum efficiency than the *crkea3* mutant. The swift, transient qE relaxation therefore “primes” cells, allowing them to recover a high PSII yield after very short dark intervals. In natural habitats, where nutrients and CO₂ are often limiting while light is abundant, *C. reinhardtii* is expected to remain continuously qE-competent (Nawrocki et al., 2020). A rapid qE decline should therefore confer a selective advantage in dynamic aquatic environments that experience frequent light-dark fluctuations, and may also improve productivity in commercial photobioreactors where cells periodically pass through dark zones during circulation (Janssen et al., 2000).

### Growth phenotypes under fluctuating light

While loss of KEA3 does not have any consistent consequences on vascular plant growth or yield (von Bismarck et al., 2023; von Bismarck et al., 2026), our results demonstrate that it markedly affects photoautotrophic growth of *C. reinhardtii*. Cells lacking CrKEA3 and pre-grown in TP under MHL to induce qE, displayed decreased colony establishment/ expansion on agar plates, with the most pronounced growth defect occurring under fluctuating-light conditions (Fig. 5A, C). This is in line with our observation that the dynamics of PSII quantum efficiency are slowed down and values are in average lower in the *crkea3* mutants relative to the WT. This in turn should negatively affect carbon assimilation during high to low light transitions. The stronger impact of KEA3 deficiency in algae, compared with higher plants, likely reflects the fewer metabolic-buffering layers available to a unicellular organism.

Unexpectedly, the decreased photoautotrophic growth of qE-competent *crkea3* in fluctuating light was paralleled by an improved low-light-pre-grown *crkea3* mutants under the same fluctuating regime (Fig. 5B, C). This phenotype cannot be as easily explained as the growth deficit in qE-competent strains as a consequence of inefficient energy conversion. NPQ analysis of the CLiP strains revealed that LL-grown *crkea3* cells induced less NPQ than WT (Fig. 3B), and the light-induced NPQ did not relax during the subsequent 5-min dark period, suggesting a lower induction of slowly relaxing components such as photoinhibitory quenching (qI). Thus, the fluctuating light regime may be less stressful for LL-grown *crkea3* cells than for WT. The LL-grown *crkea3* mutants showed a ≈ 100-fold increase in the K⁺-channel homolog KCN7, a ≈ 40-fold increase in the ammonium transporter AMT1G, and strong up-regulation of stress-related antifreeze-domain proteins (Fig. 6B). Whether these changes directly facilitate the observed growth advantage remains to be tested.

Under both light conditions, two central carbon-metabolism enzymes, pyruvate-decarboxylase 3 (PDC3) and glyceraldehyde-3-phosphate dehydrogenase C1 (GAPC1), were downregulated at the protein level in *crkea3* relative to WT. PDC3 channels fixed carbon toward mitochondrial respiration, whereas GAPC1 channels it toward starch biosynthesis (Yuan et al., 2025); reductions in both activities could perturb the cellular carbon balance, which may contribute to the differential regulation of CO_2_ concentration responsive proteins in *crkea3* when grown in MHL.

### Link between CrKEA3, CO₂ availability, and the carbon-concentrating mechanism (CCM)

We show that loss of CrKEA3 under MHL reshapes the proteome, most notably by altering components of the CCM. A suite of proteins that are normally induced by low CO₂, including the key qE component LHCSR3, is upregulated in the *crkea3* mutants, indicating that they experiences relative CO₂ limitation under photoautotrophic MHL conditions.

A plausible mechanistic explanation for this is that CrKEA3 modulates pH and thereby the bicarbonate (HCO_3_^-^)/ CO_2_ equilibrium. In line with this, our data would permit the hypothesis that both HCO₃⁻ and CO₂ can act as independent signals. This idea arises from the apparently contradictory observation that, in *crkea3* under MHL, low-CO₂-induced (LCI) components are upregulated together with the high-CO₂-responsive protein RPH1 (Soupene et al., 2002; Ruiz-Sola et al., 2023), while the low-CO_2_ induced protein FAP211 (Wang et al., 2016) is downregulated. If bicarbonate and CO₂ serve as signals for separate regulatory circuits, the conflict is resolved: the lower side of the equilibrium would drive LCI gene expression, whereas the higher side would stimulate RPH1 and repress FAP211. Distinct regulatory clusters that respond to CO₂ changes have previously been identified (Fang et al., 2012), consistent with separate signals and pathways. In Arabidopsis, increased lumen acidification as measured by increased qE was accompanied, at least transiently, by a higher stromal pH (Windenbach et al., 2026). Consequently, shifts in the HCO_3_^-^/CO_2_ equilibrium in either chloroplast compartment by CrKEA3 could underlie the altered expression of CO₂-responsive proteins. Chloroplast pH sensors are now available for *C. reinhardtii* to resolve effects of a loss of CrKEA3 (Cislaghi et al., 2026).

The CCM is activated under low CO_2_ and raises the CO_2_ concentration around Rubisco by forming a pyrenoid, a Rubisco-rich matrix surrounded by a starch sheath (Wang and Jonikas, 2020; Catherall et al., 2025). Specialized thylakoid tubules traverse the pyrenoid; within these tubules bicarbonate is protonated in the lumen to CO₂, creating a gradient that drives bicarbonate flux toward the chloroplast. In CCM-active cells, CrKEA3-dependent differences in lumen (and potentially stromal) pH would directly modulate CCM efficacy. Therefore, under low CO_2_ conditions CrKEA3 may have an additional role in regulating inorganic carbon (C_i_) flux and balance. CrKEA3 was identified as an interaction partner of the thylakoid bicarbonate transporter BST1 by co-IP (Mackinder et al., 2017). interaction could be relevant to the CCM, but it requires further validation.

### Outlook

Our analysis of KEA3 loss in *C. reinhardtii* confirms its conserved role in qE regulation, previously documented in vascular plants and diatoms, and uncovers functions that appear specific to this alga. In addition to facilitating dark qE relaxation, CrKEA3 is required for optimal photoautotrophic growth in qE-competent cells, where its loss leads to the up-regulation of CCM components. Future detailed experiments under controlled low and high CO_2_ and using newly available pH sensors will be essential to determine how CrKEA3 influences Ci flux, and whether this effect underlies the growth phenotype observed in the *crkea3* mutants.

## Author contributions

UA and IA designed the research. IA characterized CLiP *crkea3* mutants, grew and maintained all strains and performed Chl *a* fluorescence and growth analyses. TW and HHK generated *crkea3* mutants via CRISPR-Cas9. SK and BA performed immunoblot analyses. IA and FB grew strains for proteome analyses. LC-MS/MS analysis was performed by JE and IF. All authors analyzed the data. UA wrote manuscript with help from all authors

## Acknowledgements

We thank Thibault Kosuth and Bogdan Khomenko (HHU) for initial screening of CLiP *crkea3* mutants, Paulina Heinkow (MSPUB, University of Münster) for maintaining the mass spectrometers and help with protein sample preparation, Beata Szulc and Lisa-Marie Alznauer (LMU Munich) for technical assistance with generating mutants

## Data availability

Raw data and initial search outputs are available as an ARC via the PLANTDataHUB.

