## Supplementary material for "The thylakoid K^+^ exchange antiporter KEA3 affects NPQ dynamics and growth in the green algae *Chlamydomonas reinhardtii*": Fig. S

*Corresponding author e-mail: ute.armbruster@hhu.de


### Supplemental Figures:

**A**

```
>C.reinhardtii_CC-4532 v6.1|Cre16.g687450
GGCCCCGTGTCCAGCTAAAATATATTATCTGATACTTGCTTTCATTCTGTACTCGTCCTGACGCCCGTGTGAGCCCCTAGACAAAC
CTAATATCGTGCTTTAACCCTGCCAACTCTTTGACGACTGACCATGCCCTGAACACCTGGGTTTGTGTTGAGTAATATAATAGCTA
GCTAGCTTGTGCTTTCTGTCACCGTCGCCGGGCTTGCCGGGGCATGGCAAGCGGTTCTCTTCAGCGATGTGGCTTGCCATCTGTGG
CGGGGGCGACACCACGATCATGTAGACCACCGATATGCGTTGCCGCAGCCGGCCGAGGACTTCCCAGGCTTGCTCGCCGTGCGCTG
CGCCCGGACCAGCGCTCAGCCGCGCTGACCAGTTCTGGCGTCTTGAGCGGGAGAAAAGGATGGCAGAACAGCGGCGTGTGCCACTC
GCCACGCAGGCGGACGATAGCGCAGTCGAGCGAGGCGAGCATGCTCGTGCCGCTGGGGCTCGACTTTCTCACGTTCCTTTCCGCGA
CAGTGCTGGTGATCCCGCTATTCAAGTCTCTAAAGCTATCACCTGTATTGGGCTTCCTCTT//CAGCGGCGTGGTGTTGAAGCAGC
TTGGGTAAGCCGGTCGCGCGCTTTTGAGCATCGTGTCAGCGCTCGGCGCCAGCCACAGAATGCAACTCCCAGCCCCGCTAAATGCC
ACACAAGCATGTAAAATATCCGATGGCAGGGACCGCAGCGGGCGCAGGTGTAGTTCGCACGTGAACCGGGGCGGCGCGTGGGCGGT
TGTGTGGTCTCCCCGACGCCCCGTCCGACCCCTTGCAACACCCTCACAACGCGTGCTGCGGTCCGCGACCACACGCCTGACATGCA
GCCCCTTTGGCACCCTGCCTCCCCTCGCGCTGATTTCGTTCCGGCTGGCTCTGCCCGCCGTGGCCGGCCCGCCCGTTCCCACAGGC
TGTTTCAGGACCTAAAGG//ACACGGAGCGCCTAGCAGAGTTGGGTGTGCTGTTCCTGCTGTTTGAGATGGGGCTTGAGCTGTCTC
TGGACCGTCTCAAGGTGAGATGGGCGAATGGAAGGAGAGGGGG…
```

5‘ UTR
Exons
Introns
crRNA target site
Screening primers
Insertion
**Stopcodon**

**B**

```
>crkea3-1
GGCGTGTGCCACTCGCCACGCAGGCGGACGATAGCGCAGTCGAGCGAGGCGAGCATGCTCGTGCCGCTGGGGCTCGACTTTCTCAC
GTTCCTTTCCGCGACAGTGCTGGTGATCCCGCTATTCAAGTCTCTAAAGCTATCACCTGTATTGGGCTTCCTCTTGACTACAAAGA
CGATGACGACAAGTTAGCTAATTAGCCCTGGCCAGGCTTTGGGGAGGCTTAGCTACAGCGGCGTGGTGTTGAAGCAGCTTGGGTAA
GCCGGTCGCGCGCTTTTGAGCATCGTGTCAGCGCTCGGCGCCAGCCACAGAATGCAACTCCCAGCCCCGCTAAATGCCACACAAGC
ATGTAAAATATCCGATGGCAGGGACCGCAGCGGGCGCAGGTGTAGTTCGCACGTGAACCGGGGCGGCGCGTGGGCGGTTGTGTGGN
CTCCCCGACGCCCCGTCCGACCCCTTGCAACACCCTCACAACGCGTGCTGCGGTCCGCGACCACACGCCTGACATGCAGCCCCTTT
GGCACCCTGCCTCCCCTCGCGCT
```

**C**

```
>crkea3-2
GCGGCGTGTGCCACTCGCCACGCAGGCGGACGATAGCGCAGTCGAGCGAGGCGAGCATGCTCGTGCCGCTGGGGCTCGACTTTCTC
ACGTTCCTTTCCGCGACAGTGCTGGTGATCCCGCTATTCAAGTCTCTAAAGCTATCACCTGTATTGGGCTTCCTCTTCAGCGGCGT
GGTGTTGAAGCAGCTTGGGTAAGCCGGTCGCGCGCTTTTGAGCATCGTGTCAGCGCTCGGCGCCAGCCACAGAATGCAACTCCCAG
CCCCGCTAAATGCCACACAAGCATGTAAAATATCCGATGGCAGGGACCGCAGCGGGCGCAGGTGTAGTTCGCACGTGAACCGGGGC
GGCGCGTGGGCGGTTGTGTGGTCTCCCCGACGCCCCGTCCGACCCCTTGCAACACCCTCACAACGCGTGCTGCGGTCCGCGACCAC
ACGCCTGACATGCAGCCCCTTTGGCACCCTGCCTCCCCTCGCGCTGATTTCGTTCCGGCTGGCTCTGCCCGCCGTGGCCGGCCCGC
CCGTTCNNNCAGGCTGTTTCAGGACCTAAAGACTACAAAGACGATGACGACAAGCTAATTAGCTAAGCCTCCCCAAAGCCTGGCCN
GGGCTAATTAGCTAACTTGTCGTCATCGTCTTTGTAGTCNCTACAANGACGATNACGACAAGCTAATTAGCTANGCC
```

**Supplemental Fig. 1 CRISPR-Cas mediated knock-outs of *CrKEA3***

(A) Sequence of *CrKEA3* 5’ UTR, and first two exons and introns showing crRNA targets sites for mutagenesis in exon 1 and 2 to generate *crkea3-1* and *crkea3-2*, respectively as well as primers used for screening. (B) Sequencing results from *crkea3-1* with an insertion containing in-frame stop-codons in exon 1. (C) Sequencing results from *crkea3-2* with an insertion containing in-frame stop-codons in exon 2.

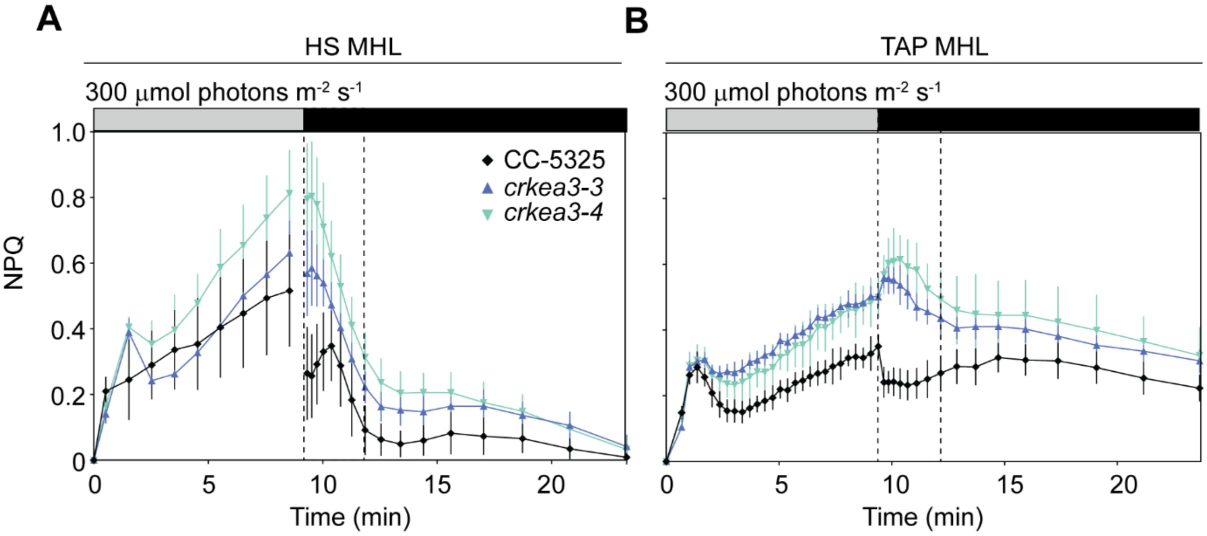


**Supplemental Fig. 2 NPQ induction and recovery in two additional growth media**

(A, B) NPQ induction at growth light intensity and subsequent dark relaxation kinetics of the wildtype CC-5325 and mutant strains *crkea3-3* and *crkea3-4* grown in High-Salt (HS, A) or Tris-Acetate-Phosphate (TAP, B) liquid cultures at 300 µmol photons $m^{-2}$ $s^{-1}$ (moderate high light, MHL). The dashes box highlights the 3 min after transition to dark, in which the most dynamic NPQ changes occur.

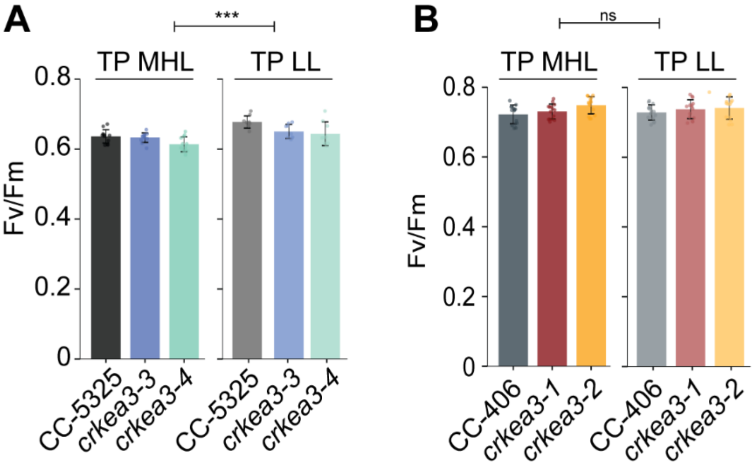


**Supplemental Fig. 3 Fv/Fm remains unaffected in the *crkea3* strains**

(A) Maximum quantum yield of PSII (Fv/Fm) of CC-5325 or CC-406 based strains grown under moderate high light (MHL, 300 $\mu mol\ m^{-2}\ s^{-1}$) or low light (LL, 30 $\mu mol\ m^{-2}\ s^{-1}$). Shown is mean ± SD (N = 9; except for CC-5325 MHL where N = 12). ***$p < 0.0001$ (two-way ANOVA); ns = not significant. No significant genotype-specific differences were detected (i.e. differences in both mutants compared to their background strain).

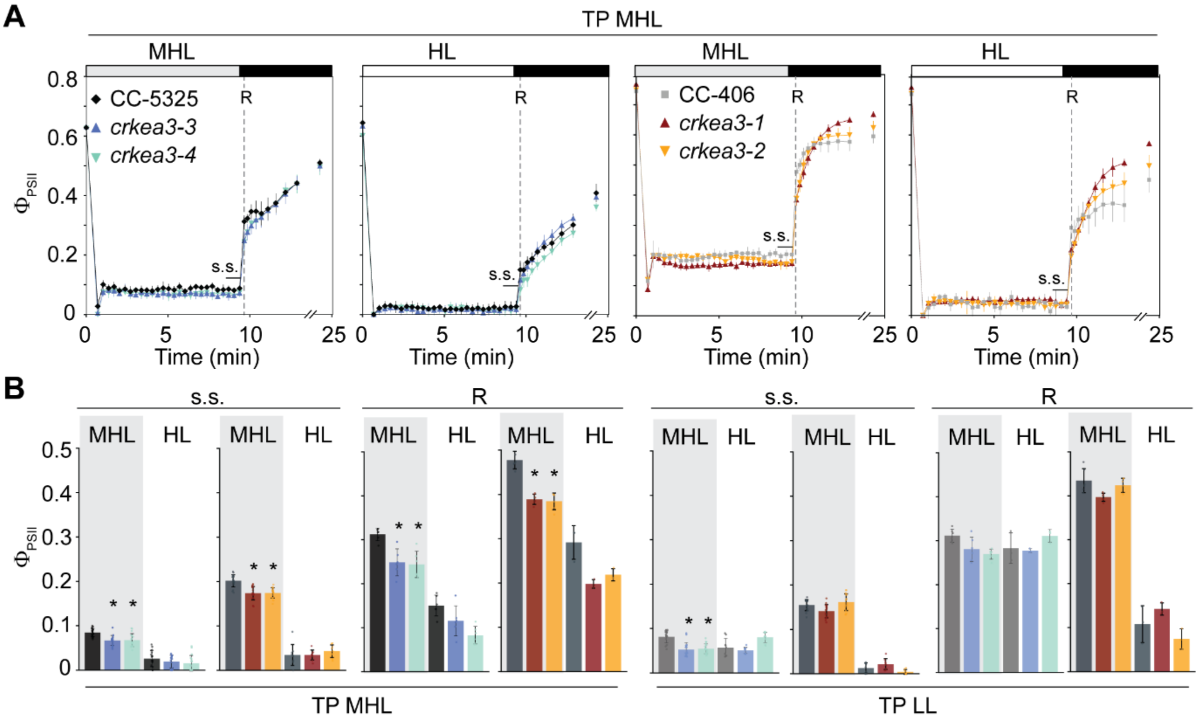


**Supplemental Fig. 4 PSII quantum yield of WT and *crkea3* strains during light induction/recovery**

(A) PSII quantum efficiency ($\Phi_{PSII}$) of CC-5325, *crkea3-3* and *crkea3-4*, or CC-406, *crkea3-1* and *crkea3-2* grown in TP medium at moderate high light (MHL, 300 $\mu mol\ m^{-2}\ s^{-1}$). Measurements were taken during light induction at MHL or high light (HL, 700 $\mu mol\ m^{-2}\ s^{-1}$, right) and during subsequent dark relaxation. Data points at the end of the induction are labelled “s.s.” for steady-state; the first dark-relaxation point is labelled “R”. (B) PSII quantum efficiency ($\Phi_{PSII}$) during steady state (s.s.) or dark relaxation (R) of CC-5525 or CC-406- based strains with the actinic light intensities during the induction phase shown at the top of each panel and the growth condition indicated below. Colour coding follows panels A. (A-B) Shown is mean ± SD (N = 6; except for CRISPR-Cas HL where N = 3). Asterisks denote that values of each of the two mutants differed significantly from the corresponding WT within the specific treatment (ANOVA + Tukey or Kruskal-Wallis + Dunn, $*p < 0.05$).

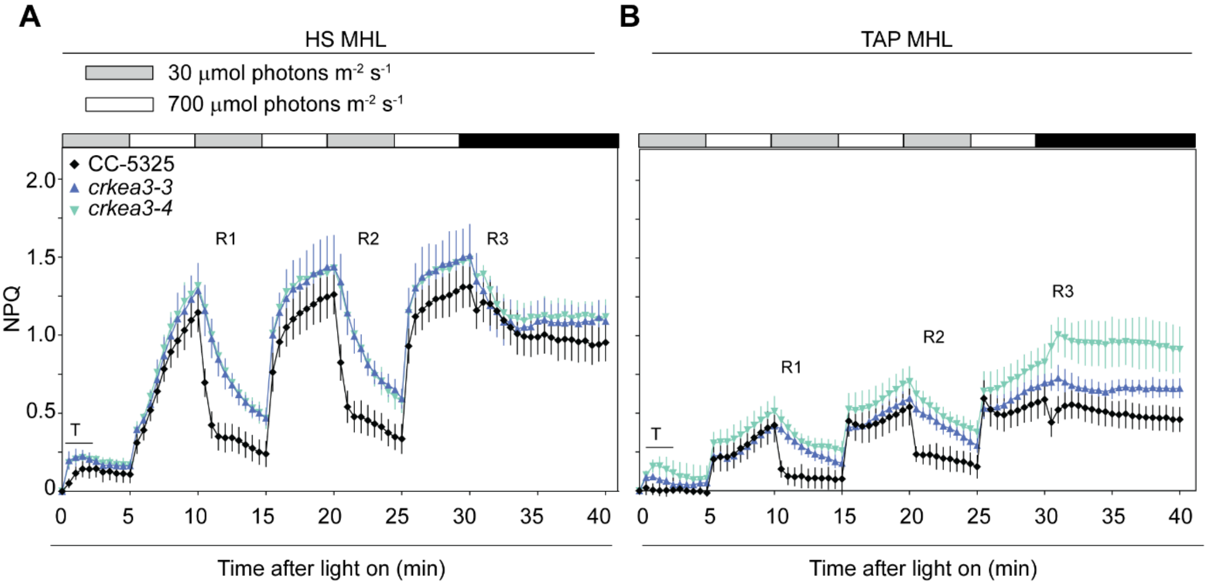


**Supplemental Fig. 5 NPQ during light fluctuations in two additional growth media**

(A, B) NPQ during light fluctuations and final dark phase (as indicated on top of the graphs) of the wildtype CC-5325 and mutant strains *crkea3-3* and *crkea3-4* grown in High-Salt (HS, A) or Tris-Acetate-Phosphate (TAP, B) liquid cultures at 300 µmol photons $m^{-2}$ $s^{-1}$ (moderate high light, MHL). Shown is the mean of N=6 ± SD. R1-R3 indicate the three different relaxation phases to be compared between the different growth media (Fig. 3), T indicates the phase of transient NPQ in the first low light phase.

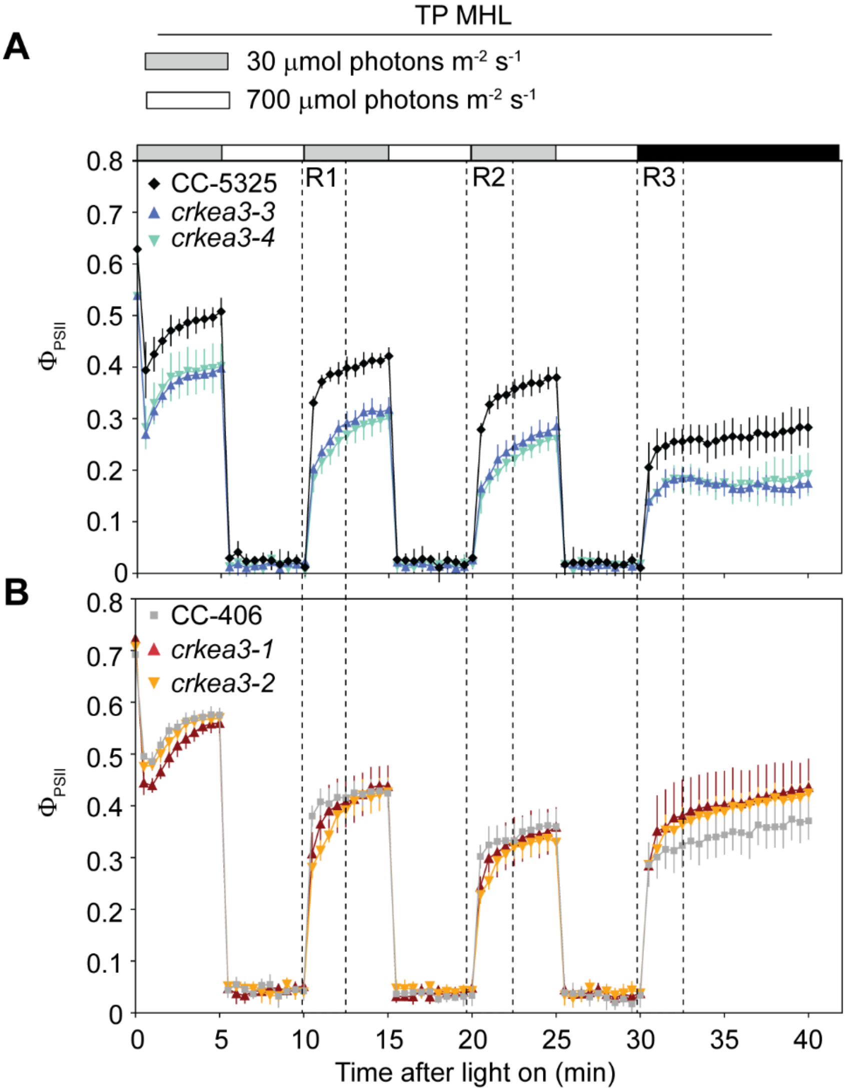



**Supplemental Fig. 6 PSII quantum yield of WT and *crkea3* strains during light fluctuations**

(A,B) PSII quantum efficiency ($\Phi_{PSII}$) of (A) CC-5325, *crkea3-3* and *crkea3-4*, and (B) CC-406, *crkea3-1* and *crkea3-2* grown in TP medium at moderate high light (MHL, 300 μmol $m^{-2}$ $s^{-1}$) during light fluctuations and final dark phase (as indicated on top of the graphs). Shown is the mean of N=6 ± SD. R1-R3 indicate the three different relaxation phases.

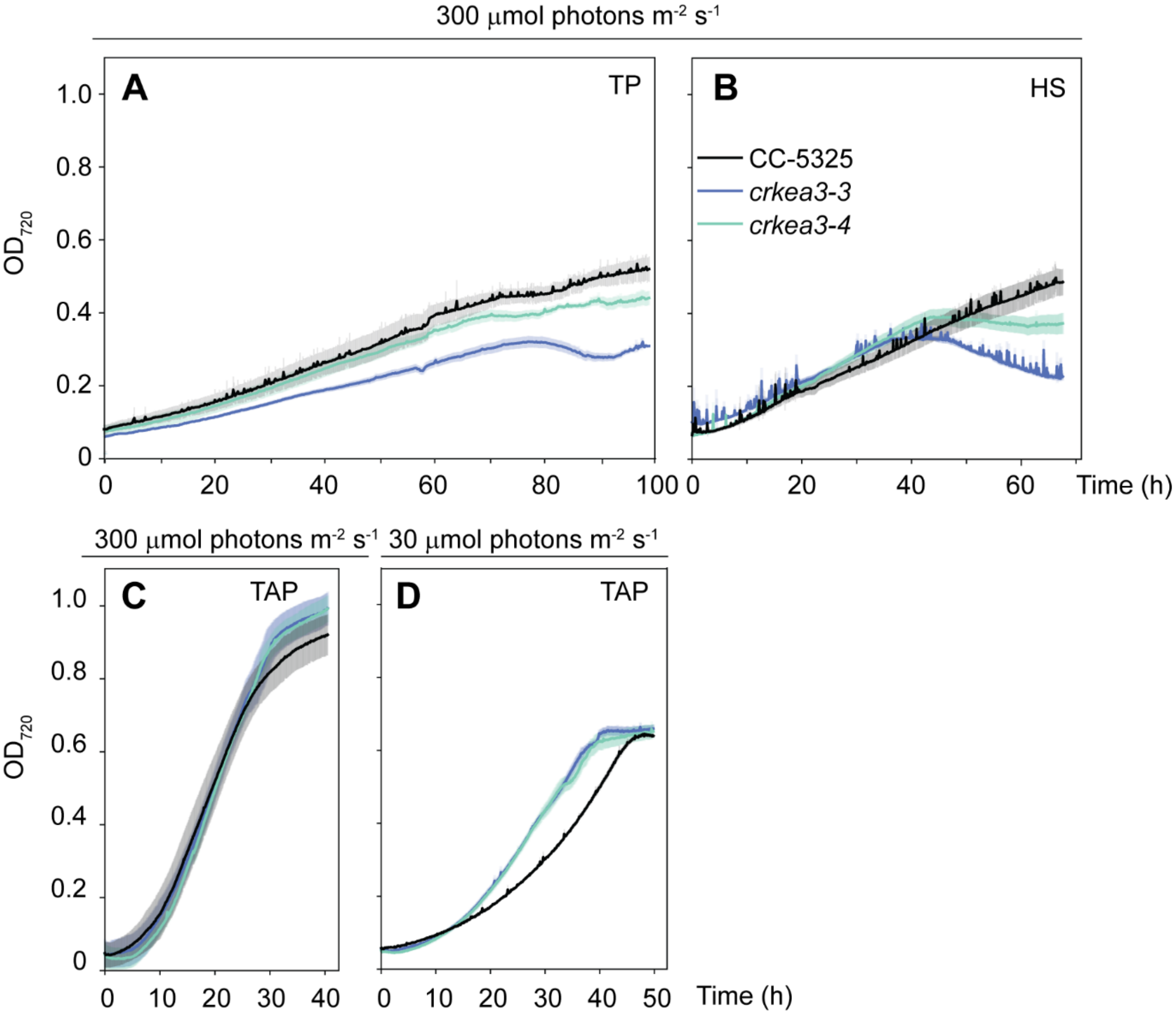


**Supplemental Fig. 7 Growth curves of strains in different media and light conditions**

(A-B) $OD_{720}$ was recorded of CC-5325, *crkea3-3* and *crkea3-4* during growth in multicultivators at 300 µmol photons $m^{-2}$ $s^{-1}$ in the minimal media High-Salt (HS, A) and Tris-Phosphate (TP, B). Shown is mean ± SD of a moving average of 3 (A, N = 4; B, N = 8 for WT, N=4 for mutants). (C-D) $OD_{720}$ of strains growing under mixotrophic conditions in Tris-Acetate-Phosphate (TAP) media in multicultivators at 300 (C) and 30 µmol photons $m^{-2}$ $s^{-1}$ (D). Shown is mean ± SD of a moving average of 3 (C, N = 8; D, N =4).
